# Link between movement tactics and survival in a hunted population

**DOI:** 10.64898/2026.12.11.770116

**Authors:** Inès Khazar, Nicolas Morellet, Arnaud Bonnet, Yannick Chaval, Bruno Lourtet, A.J. Mark Hewison, Nadège C. Bonnot

## Abstract

Individuals differ consistently in their average behaviour but also in their variability around this behavioural type. These differences can have fitness consequences. Although the link between personality and survival has been intensely studied over the past decades, much less is known about the potential link between survival and intra-individual variation. For instance, more plastic individuals can better adjust their behaviour to changes in risk levels (i.e. individual plasticity). Moreover, more unpredictable individuals have been shown to better escape predators. Using repeated observations from 505 free-ranging GPS-collared European roe deer (*Capreolus capreolus*) living in a human-modified landscape where hunting takes place, we quantified two movement traits indexing risk-taking: the probability of using risky-open habitat during daytime and the diurnality of the proximity to roads. We then estimated among-individual and intra-individual variability to characterise, respectively, individuals’ behavioural type and predictability, and investigated their influence on mortality from hunting, dog predation, natural causes and road collisions. Because intra-individual variability was estimated as the total variance, it is important to note that our index of predictability likely also captures plastic adjustments to unmeasured environmental changes. Overall, we found associations between roe deer behavioural types and survival, with individuals that used risky habitats more frequently that tended to suffer a higher mortality from hunting, while individuals that moved closer to roads at night than during the day had higher mortality from road collisions. Predictability in risk-taking also had an influence on survival, as predictable individuals were more likely to die from hunting or be predated by dogs. While most studies have focused on the influence of animal personality on individual performance, our results suggest that intra-individual variability is an important dimension of individual variation on which natural selection can act.

## Introduction

Among-individual variation in behaviour and more particularly animal personality (Réale et al. 2007) may have important consequences on population processes, such as range expansion and colonisation (Duckworth and Badyaev 2007) or predator-prey interactions (Pettorelli et al. 2015). Notably, personality differences have been shown to drive among-individual differences in fitness-related life history traits (Smith and Blumstein 2008). Bolder individuals are expected to have a shorter lifespan and a higher growth rate, as well as to reproduce earlier in their life than shyer individuals (Réale et al. 2010). For example, in an experimental design on common voles (*Microtus arvalis*), bold males produced more offspring than shy males (Eccard et al. 2022). However, individuals do not only differ in their personality, but also in their capacity to adjust their behaviour to changes in environmental conditions, i.e. their behavioural plasticity (Stamps and Biro 2016) as well as in the degree to which their expressed behaviour in a given context varies around their behavioural type, not necessarily in response to environmental cues, i.e. their predictability (Stamps et al. 2012). Individual variations in predictability can be used to characterise the degree of specialisation in a given behaviour, with predictable individuals being specialists and unpredictable individuals being generalists (Hertel et al. 2021). Such variation in predictability within populations can also have fitness consequences. For example, male fallow deer (*Dama dama*) with intermediate levels of predictability in their aggressiveness had a higher mating success than males with extreme (low or high) predictability (Jennings et al. 2013). Barn owls (*Tyto alba*) with more predictable movement patterns had also lower survival than more unpredictable individuals (Cain et al. 2023). This may reflect an antipredator function of unpredictability. Indeed, unpredictable (‘protean’) behaviour (Humphries & Driver 1970), may prevent predators from anticipating prey reactions, hereby reducing their ability to accurately target and capture prey, and potentially enhancing the prey ability to evade predators (Jones et al. 2011, Richardson et al. 2018). Finally, although plasticity and predictability are conceptually distinct, it is important to note that when predictability is measured from repeated observations in the wild, it may also encompass some plastic response to unmeasured external conditions, i.e. individual plasticity (Westneat et al. 2015, Réale et al. 2026).

The expectations for personality-dependent differences in fitness components are based on the notion of life-history trade-offs driven by alternative behavioural tactics within the framework of behavioural syndromes (see Réale et al. 2010). Indeed, individuals have to perform essential but mutually exclusive behaviours, such as resource acquisition or risk avoidance, in a limited amount of time (Stearns 1989). These behavioural trade-offs mediate life-history trade-offs, whereby individuals allocate their resources to different functions, such as survival, growth or future reproduction (Dammhahn et al. 2018). In North American red squirrels (*Tamiasciurus hudsonicus*), risk-taking females had better quality territories, leading to better overwinter offspring survival, but they survived less than risk-averse females (Boon et al. 2008), exemplifying the trade-off between survival and reproduction. Individuals differ in how they solve these trade-offs, notably depending on their personality, which can be reflected in behavioural syndromes (Réale et al. 2010). When constrained by time, bold individuals will solve the trade-off between resource acquisition and risk avoidance by taking more risks to acquire more or better-quality resources, while shy individuals will take less risks, but acquire less or poorer quality resources (Sih et al. 2004). This difference in behavioural syndromes will then be reflected in personality-dependent differences in fitness components. Additionally, different causes of death might also exert contrasting selection pressures on behavioural traits. For example, bolder elk took more risks during the hunting season by not reducing their activity (measured through step length) and, as a result, were harvested more frequently by hunters than shyer individuals (Ciuti et al. 2012), providing some evidence of human-mediated selection on behavioural traits. Individuals differ in the risks they are exposed to, leading to a non-random selection of personalities depending on the nature and level of a given mortality threat. These individual differences can scale up to the population level, generating for example some phenotype-environment correlations through natural selection (Nicolaus and Edelaar 2018).

Using the GPS monitoring of 505 roe deer, we studied the influence of personality, through behavioural types, and predictability in two movement-based risk-taking traits, on survival. Because this population is exposed to several independent mortality threats (i.e. hunting, predation by dogs, road collisions, natural causes), we investigated the link between personality and the cause of death. Since there are no natural predators of adult-sized roe deer in this population, mortality is mainly due to anthropogenic causes. Thus, we expected that bolder individuals who use open habitats more during daytime, when human-related risks are highest, (i) would be more likely to die from hunting (Bonnot et al. 2013), (ii) to be predated by dogs and (iii) would be less likely to die of natural causes (e.g. starvation or disease). Indeed, the use of the open agricultural habitats during risky periods exposes individuals to a greater risk but facilitates the acquisition of larger quantities of more nutritious resources (Abbas et al. 2011, Morellet et al. 2011). Additionally, as the majority of deer vehicle collisions occur at night (Hothorn et al. 2015) when roe deer are most active (Bonnot et al. 2020), we predicted that (iv) individuals that ventured closer to roads during nighttime compared to daytime would be more prone to die in road collisions. Since we define bolder individuals as getting closer to roads during daytime compared to nighttime, as traffic during the day is more important and thus incurs more disturbance for roe deer, our prediction would mean that shy individuals suffer a survival cost from road collisions compared to bold individuals. Moreover, as unpredictability might be a component of an individual’s antipredator strategy, we expected that (v) more predictable individuals in terms of risk-taking would have a higher predation risk, i.e. due to hunting and dog predation, but that (vi) predictability would not influence the risk of dying from natural causes or road collisions. In this study, we define predictability as the intra-individual variability in the two movement traits, meaning that we do not distinguish between plasticity and predictability as defined in the animal personality framework (Hertel et al. 2020). Our measure of predictability therefore encompasses both intrinsic individual consistency and plastic responses to environmental conditions (Réale et al. 2026), as it is not possible to measure strict intrinsic consistency in wild animals (Westneat et al. 2015).

## Material and methods

### Study site

The study was carried out in the “Vallées et Coteaux de Gascogne,” a long-term research area in south-western France near Aurignac (43.22°N, 0.88°E), spanning around 19,000 hectares. We generated a detailed land-use map of the area using high-resolution aerial imagery from IGN’s BD Ortho database (http://professionnels.ign.fr/bdortho-50cm). The landscape is heterogeneous and highly fragmented, with habitats ranging from open agricultural fields and natural meadows to small woodlands and extensive forests, interspersed with hedgerows and human infrastructures, including a dense road network (Hewison et al. 2009). Within this landscape, roe deer were captured annually and monitored at seven local sites representing a gradient of habitat composition, from fully forested areas to predominantly open environments. This population is subject to hunting for most of the year: drive hunting is permitted during the general open season from the second Sunday of September to the end of February, while stalking is allowed from 1 June to the end of the general season, mainly during summer for trophy hunting. Stalking is generally thought to cause less disturbance than drive hunting (Grignolio et al. 2011; Bonnot et al. 2013). Other mortality causes in the population comprise road collisions, natural causes (e.g. starvation and diseases), predation by errant dogs, drowning and rare accidental events (*Supplementary Material*).

### Data collection and processing

Between 2005 and 2024, we captured and equipped 604 individuals during winter (November– March) using drive-netting. Individuals were tranquilized with acepromazine (Calmivet 0.3 cc; Montané et al. 2003) and temporarily held in wooden retention boxes (see Bonnot et al. 2017; Khazar et al. 2025 for full capture procedures). Each individual was sexed and aged using tooth examination and classified into three age categories: juveniles (<1 year), yearlings (1–2 years), and adults (>2 years; Hewison et al. 1999). We fitted roe deer with GPS collars (Lotek GPS 3300, Vectronic Plus-1C, or Vectronic Vertex) programmed to automatically drop off after 48 weeks. Collars collected locations every 6 hours throughout the year, until drop-off (four fixes during a day, at 00:00, 06:00, 12:00, 18:00). Erroneous or aberrant locations were removed following Bjørneraas et al. (2010) and represent 0.1% of all fixes. Individuals monitored for less than one month or with fewer than 50 GPS locations (n = 31) were excluded. To minimize short-term behavioural bias following capture, all locations from the first seven days post-capture were also excluded (Morellet et al. 2009). We excluded dispersing juveniles (n = 55, identified with a segmentation method, Ducros et al. 2020), because they exhibit more exploratory behaviour and take more risks during dispersal (Debeffe et al. 2013). In total, we used a sample of 505 individuals for this analysis, with 256 adults, 98 yearlings and 199 philopatric juveniles, made up of 215 males and 290 females. Note that 45 individuals were followed for multiple years at different ages.

### Movement traits

To characterise boldness in roe deer, we derived two movement-related traits from GPS data: the probability of using open habitats during daytime (P_OH_) and the diurnality of the distance to roads (D_road_). These traits have previously been shown to reflect consistent individual differences in free-ranging roe deer, displaying both intra-individual repeatability and among-individual variation (Khazar et al. 2025). The **probability of using open habitats during daytime (P_OH_)** is a personality trait associated with boldness (Bonnot et al. 2015), as open habitats, while generally offering higher food availability, are perceived as higher-risk environments by roe deer, particularly during daytime (Bonnot et al. 2013). We focused on GPS fixes recorded at noon to quantify daytime use of open habitats. For each individual and month, we calculated P_OH_ as the proportion of daytime fixes occurring in open habitats (all non-forest habitat types) relative to the total number of daytime fixes. The **diurnality of the distance to roads (D_road_)** is another movement-based personality trait linked to boldness in roe deer (Khazar et al. 2025). Using GPS locations recorded at noon and midnight, we calculated the average distance to roads during daytime (*D*_day_) and nighttime (*D*_night_). D_road_ captures an individual’s tendency to approach roads during the day, when traffic is important, relative to their overall distance to roads. For each individual and month, we calculated this trait as follows: 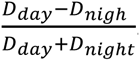. Bold individuals have higher values of P_OH_ (closer to 1) or lower values of D_road_ (closer to -1), meaning they use open habitats more frequently during the risky daytime hours or venture closer to roads during the day, when traffic is heavier, compared to their distance to roads during the night. P_OH_ is a trait that measures individual exposure to risks while D_road_ evaluates the adjustment of individuals to temporal changes in risk. Both traits were calculated monthly. We obtained a mean number of values of 10.8 per individual (sd = 5.6; range = 2 -43) for each of the two traits. In total, our dataset comprised 5,442 individual-months. All analyses were performed with the R software version 4.5.0 (R Core Team 2025) and RStudio version 2025.5.0.496 (Posit Team 2025).

### Survival data

Survival data was extracted from the known-fate monitoring of individuals, and the month of death is certain for individuals equipped with GPS, GSM or VHF collars. The cause of death was determined through visual observation performed by experienced handlers. Hunting, poaching (considered as hunting in the following analyses), road collisions or predation casualties could be strictly identified by specific injuries or information from the local hunting association. Predation was distinguished from scavenging by the presence of bruises on muscles. Since there is no wild large carnivore in our study site, all predation events were the results of errant dogs (i.e. rural free-ranging dogs *sensu* Ritchie et al. 2014). Overall, the cause of death was assigned when it was certain or recorded as unknown when no conclusion could be drawn (36% of death events). Individuals still alive at the end of the monitoring period (collar drop-off or removal at recapture) were right-censored. We evaluated survival as a function of the calendar month (January to December). Generally, animals were monitored for one year (around 11 months), but some were monitored for multiple years (n = 75, including 45 individuals that were monitored multiple years but at different ages, i.e. as juveniles or yearlings then adults).

### Statistical analysis

#### Personality and predictability

To characterise an individual behavioural type (i.e. mean behaviour, Hertel et al. 2020), we calculated the average value of the trait for each individual (hereafter mean P_OH_ or mean D_road_) over the whole monitoring period. We assessed individual predictability in risk-taking by calculating the intra-individual variance of P_OH_ and D_road_ (hereafter IIV). In animal personality research, individual predictability is usually calculated after accounting for among-individual differences in behavioural type and plasticity (Stamps et al. 2012) through double-hierarchical generalised linear models and corresponds to the intra-individual residual variance (rIIV, Cleasby et al. 2015). However, predictability measured in the wild, i.e. in uncontrolled environments, often encompasses plastic responses to unmeasured environmental factors (Westneat et al. 2015) making it difficult to disentangle plasticity and predictability in field studies (Mitchell et al. 2016). As our aim is to understand the relative influences of personality and intra-individual variability on survival, we used the total IIV of the behavioural traits as a measure of predictability, even though this likely incorporates some differences due to individual plasticity to given, but unknown, environmental drivers. We considered individuals with a higher IIV as less predictable (more unpredictable) than individuals with a lower IIV (Mitchell et al. 2021).

### Survival analysis

To study the influence of personality and predictability on survival, we used discrete time survival models, which are generalised Cox models (Therneau and Grambsch 2000) with less strict assumptions on proportional hazards (Maul 1994). We divided the study frame into monthly intervals, corresponding to monthly evaluations of risk-taking behaviour and survival probability. Hence, the assumption of proportional hazards only needs to be fulfilled within each given month, which is particularly important in cause-specific mortality studies, where hunting pressure, for example, varies markedly across months (Suresh et al. 2022). We then assessed the survival of each individual for each month and assigned a value of 1 if a mortality event occurred during this month (0 otherwise). We built four cause-specific survival models in which mortality events corresponded to death due to a specific cause (hunting, dog predation, natural causes and road collisions). Censored individuals corresponded to individuals that were still alive at the end of the monitoring period or had died due to a different cause. We evaluated i/ the influence of P_OH_ on death from hunting, dog predation and natural causes, and ii/ the influence of D_road_ on death in road collisions.

We used the “recurrent model” defined by Fieberg and DelGuidice (2009); hence, we included a random effect of the year of capture to account for unmeasured variation in mortality risk across years. We ran one model for each behavioural trait, P_OH_ and D_road_, and each cause-specific mortality, including the mean value and intra-individual variance of the trait. We included age class (juvenile, yearling or adult) and sex as fixed effects. To evaluate monthly survival, we included the month of the year as a factor, with the reference level set to January. We added the individual’s identity as a random effect to account for repeated measures per individual, notably for individuals monitored during more than one year who feature multiple times in a given month-specific group. We modelled monthly survival with a Bernoulli distribution and a complementary log-log link function, which generates coefficient estimates that can be interpreted as hazard ratios, HRs hereafter, when exponentiated (Suresh et al. 2022). We ran all models over 4 chains for 80,000 iterations, with a warm-up of 20,000 and a thinning parameter of 20.

To evaluate the existence and strength of the effects, we used the practical significance (hereafter PS, Makowski et al. 2019). This unidirectional equivalence test combines two Bayesian estimators of existence and effect size: the probability of direction (p_d_) and the Region Of Practical Equivalence (ROPE) factor (Makowski et al. 2019). The first evaluates the existence of an effect while the second indicates if the effect is statistically negligible. Thus, the practical significance represents the probability that an effect exceeds a threshold in a given direction (Weller et al. 2022). Values above 0.5 can be considered significant, but to be conservative, we chose to interpret effects with a practical significance above 0.75 as existent and statistically non-negligible. We also considered effects with a 0.7 < PS < 0.75 as observed trends (Murphy et al. 2023).

## Results

### Personality differences in mortality from hunting

The behavioural type in P_OH_ had no significant impact on the instantaneous risk of being hunted, although individuals that used open habitats more during daytime tended to be 26% more likely to die from hunting (HR=1.26 [0.80, 2.05], PS=0.71). However, individual predictability in P_OH_ significantly influenced the mortality risk associated with hunting, with more predictable individuals (i.e. with lower IIV) being 31% more likely to be hunted (HR=0.69 [0.37, 1.18], PS=0.83, Figure 1).

**Figure 1.**
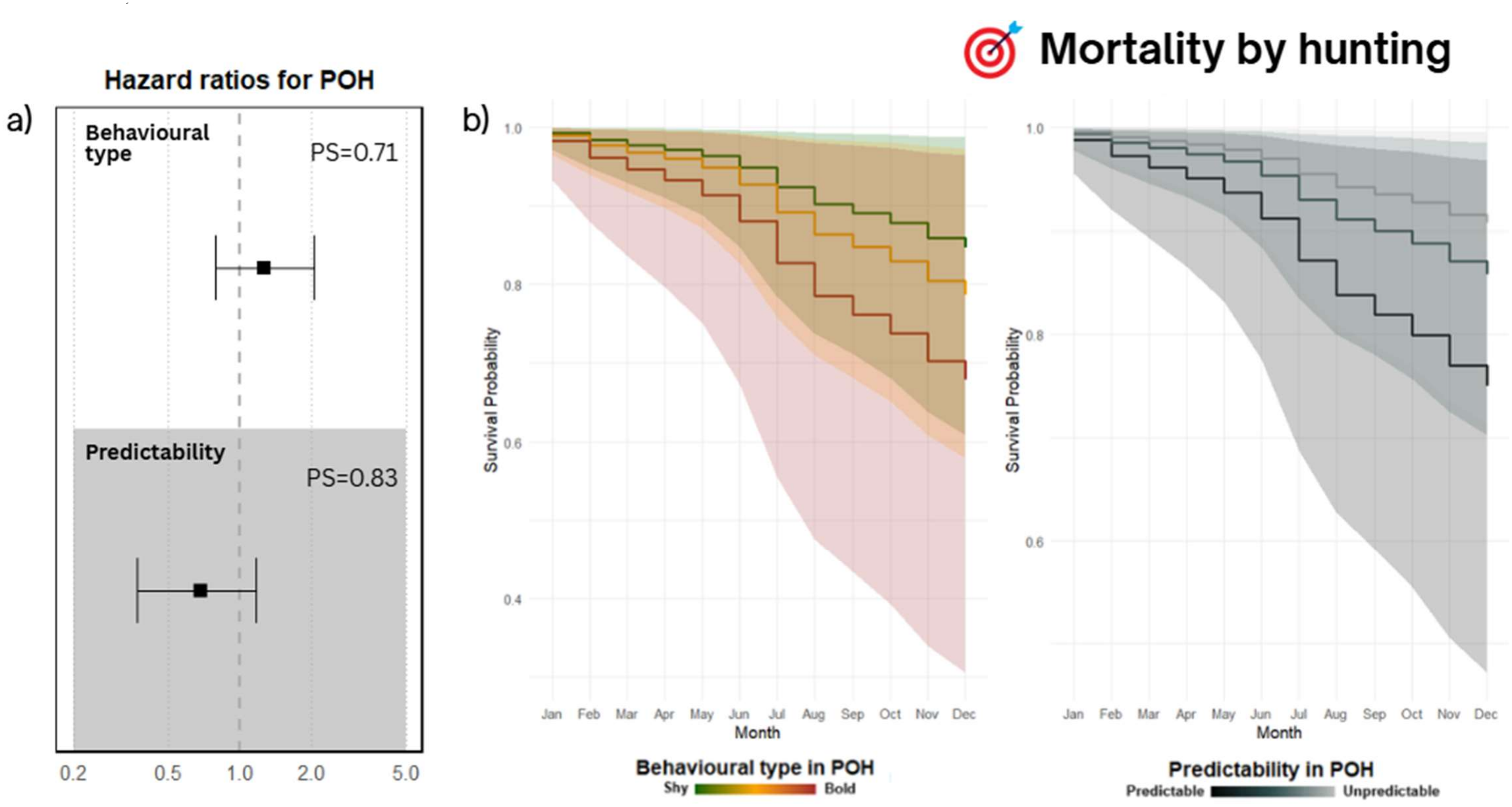
a) Effects of behavioural type and predictability in risk taking on the hazard of hunting mortality in roe deer. Hazard ratios are shown with their practical significance (PS). Hazard ratios above 1 indicate a higher instantaneous risk of mortality. Effects were considered significant and non-negligible when their practical significance value (PS) was above 0.75. Observed trends were characterised by 0.7 < PS < 0.75. **b) Predicted survival probability of roe deer from hunting over the year in relation to individual behavioural type and predictability in the probability of using open habitats during daytime (P_OH_).** The left panel shows the influence of the mean value of P_OH_ (behavioural type) on survival over time. Curves are shown for values of 0, 0.5 and 1 of P_OH_, respectively characterising shy (green), intermediate (orange) and bold (brown) individuals. The right panel shows the influence of individual predictability in P_OH_ on survival over time. Curves are shown for values of 0, 0.06 and 0.12 of rIIV in P_OH_, from predictable (black) to unpredictable (light grey) individuals.

### Personality differences in mortality from dog predation

Neither behavioural type (HR=1.29 [0.72,2.38], PS=0.69) nor predictability in P_OH_ had a significant impact on the instantaneous risk of predation by dog, although there was a tendency for more predictable individuals to be at a 26% higher risk (HR=0.74 [0.37,1.38], PS=0.72, Figure 2).

**Figure 2.**
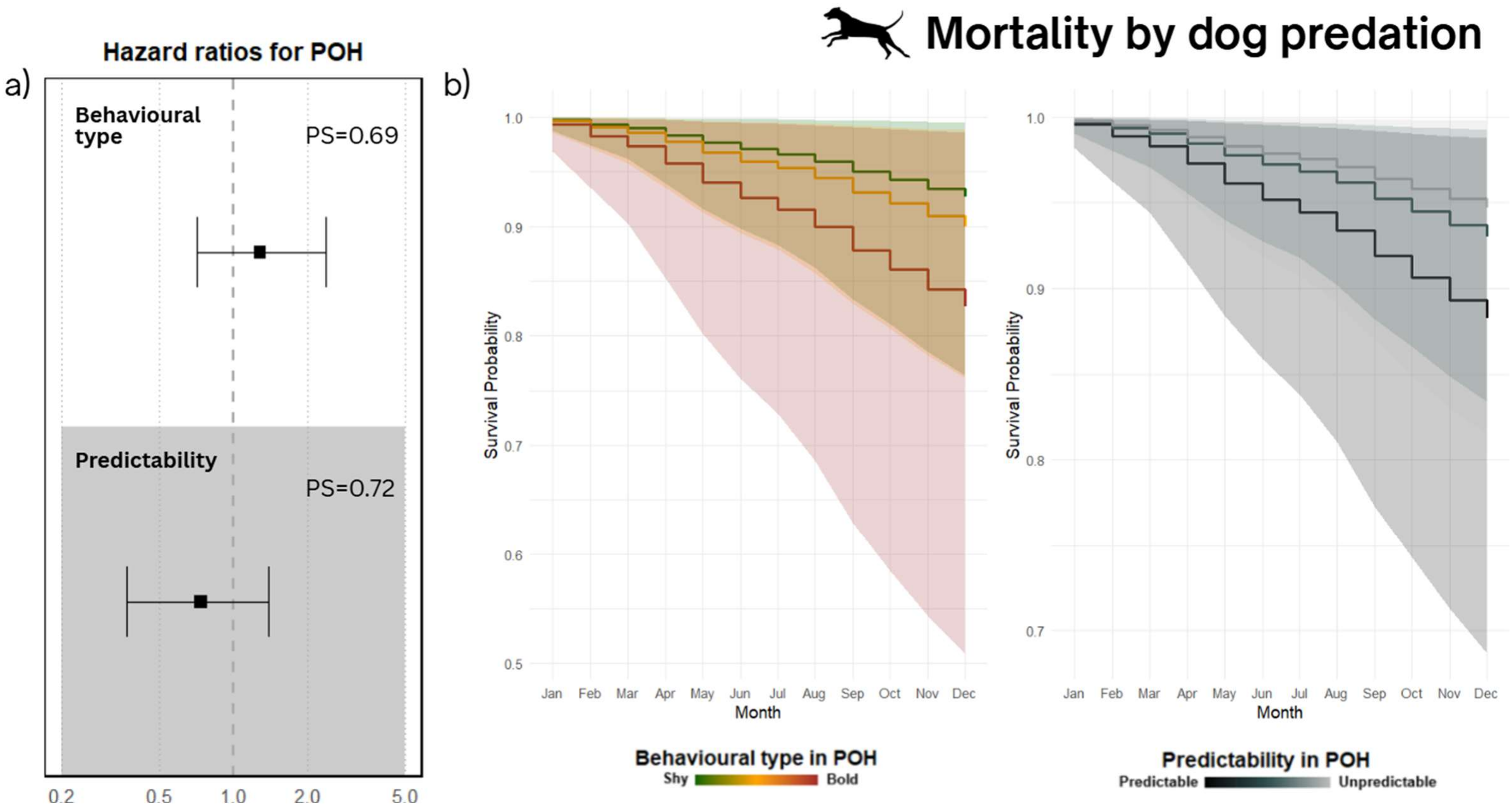
a) Effects of behavioural type and predictability in risk taking on the hazard of dog predation mortality in roe deer. Hazard ratios are shown with their practical significance (PS). Hazard ratios above 1 indicate a higher instantaneous risk of mortality. Effects were considered significant and non-negligible when their practical significance value (PS) was above 0.75. Observed trends were characterised by 0.7 < PS < 0.75. **b) Predicted survival probability of roe deer from dog predation over the year in relation to individual behavioural type and predictability in the probability of using open habitats during daytime (P_OH_).** The left panel shows the influence of the mean value of P_OH_ (behavioural type) on survival over time. Curves are shown for values of 0, 0.5 and 1 of P_OH_, respectively characterising shy (green), intermediate (orange) and bold (brown) individuals. The right panel shows the influence of individual predictability in P_OH_ on survival over time. Curves are shown for values of 0, 0.06 and 0.12 of rIIV in P_OH_, from predictable (black) to unpredictable (light grey) individuals.

### Personality differences in mortality from natural causes

Neither behavioural type (HR=0.78 [0.37,1.60], PS=0.65) nor predictability (HR=1.15 [0.58,2.17], PS=0.55) in P_OH_ had a significant influence on the instantaneous risk to die from natural causes (Figure 3).

**Figure 3.**
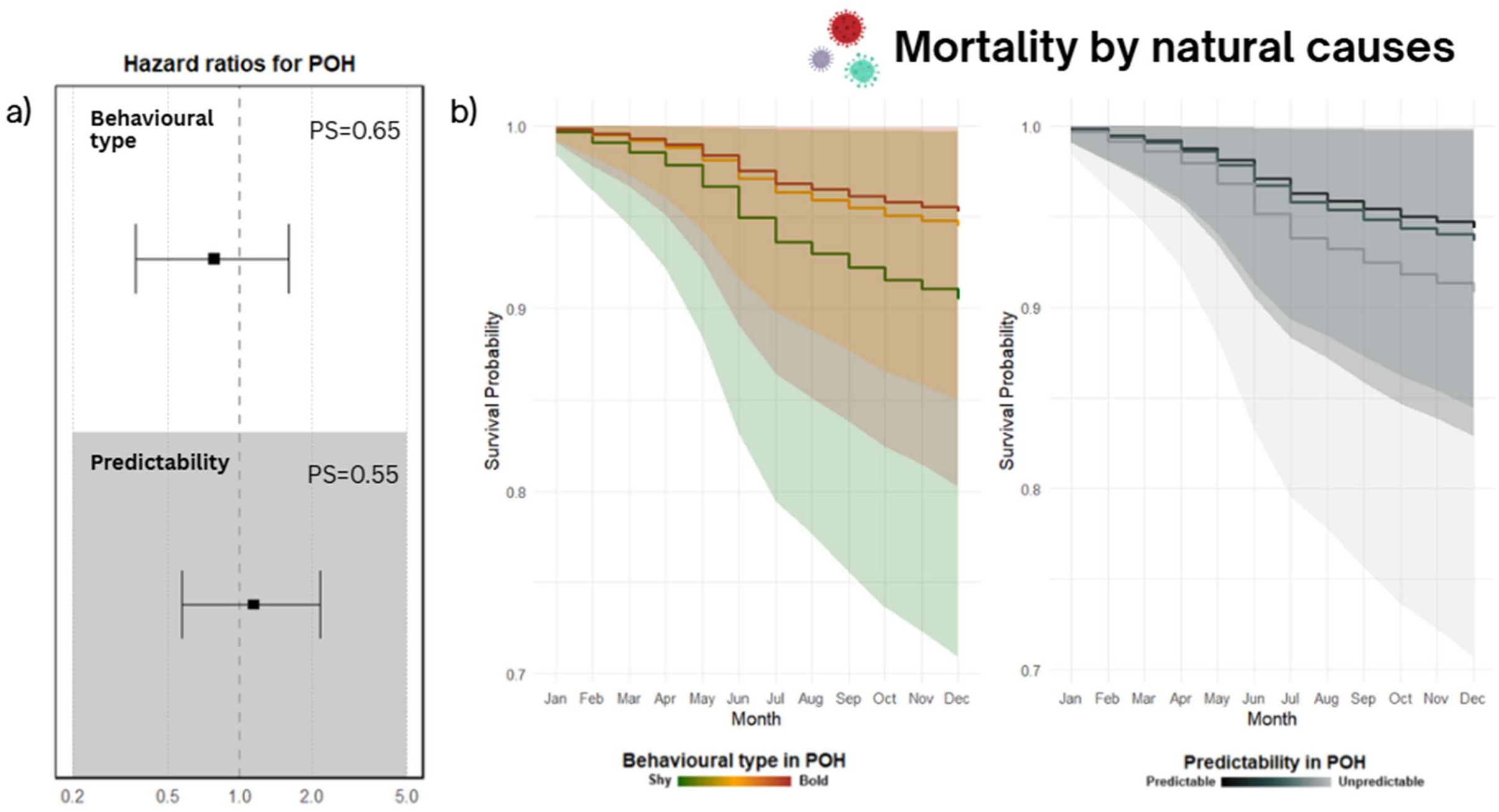
a) Effects of behavioural type and predictability in risk taking on the hazard of mortality from natural causes in roe deer. Hazard ratios are shown with their practical significance (PS). Hazard ratios above 1 indicate a higher instantaneous risk of mortality. Effects were considered significant and non-negligible when their practical significance value (PS) was above 0.75. Observed trends were characterised by 0.7 < PS < 0.75. **b) Predicted survival probability of roe deer from natural causes over the year in relation to individual behavioural type and predictability in the probability of using open habitats during daytime (P_OH_).** The left panel shows the influence of the mean value of P_OH_ (behavioural type) on survival over time. Curves are shown for values of 0, 0.5 and 1 of P_OH_, respectively characterising shy (green), intermediate (orange) and bold (brown) individuals. The right panel shows the influence of individual predictability in P_OH_ on survival over time. Curves are shown for values of 0, 0.06 and 0.12 of rIIV in P_OH_, from predictable (black) to unpredictable (light grey) individuals.

### Personality differences in mortality from road collisions

The behavioural type in the diurnality of the distance to roads (D_road_) significantly influenced the instantaneous risk to die in a traffic accident, such that individuals that moved further away from roads during the day compared to nighttime had a 79 % higher risk of dying in a road collision (HR=1.79 [1.03,3.26], PS=0.96). However, predictability in D_road_ had no substantial effect on the risk of mortality from road collisions (HR=0.94 [0.58,1.46], PS=0.41, Figure 4).

**Figure 4.**
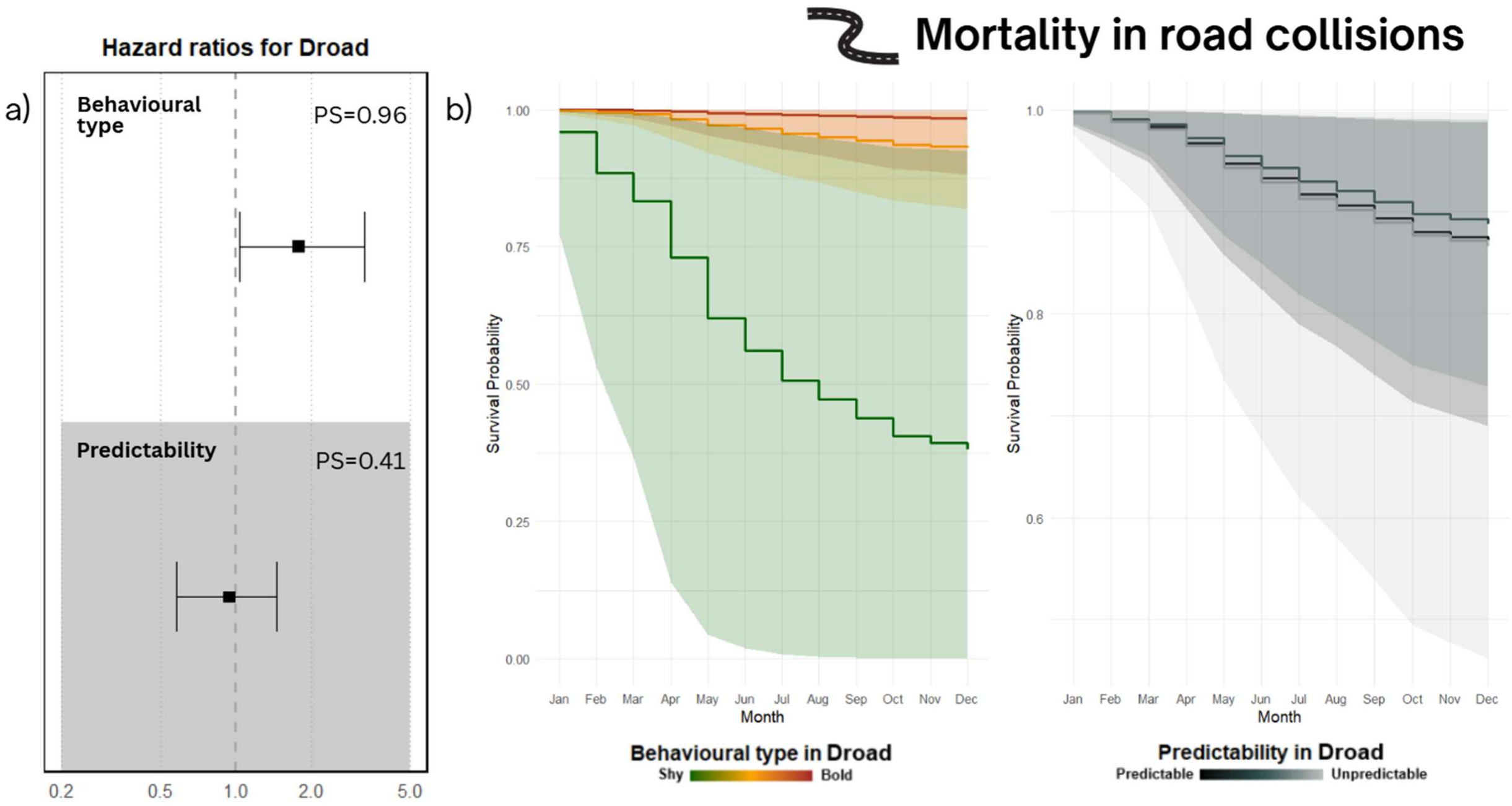
a) Effects of behavioural type and predictability in risk taking on the hazard of mortality from road collisions in roe deer. Hazard ratios are shown with their practical significance (PS). Hazard ratios above 1 indicate a higher instantaneous risk of mortality. Effects were considered significant and non-negligible when their practical significance value (PS) was above 0.75. Observed trends were characterised by 0.7 < PS < 0.75. **b) Predicted survival probability of roe deer from road collisions over the year in relation to individual behavioural type and predictability in the diurnality of distance to roads (D_road_).** The left panel shows the influence of the mean value of D_road_ (behavioural type) on survival over time. Curves are shown for values of 0.5, 0 and -0.5 of D_road_, respectively characterising shy (green), intermediate (orange) and bold (brown) individuals. The right panel shows the influence of individual predictability in D_road_ on survival over time. Curves are shown for values of 0, 0.04 and 0.08 of rIIV in D_road_, from predictable (black) to unpredictable (light grey) individuals.

## Discussion

Differences in personality and movement tactics may have important consequences on individual performance, and notably on survival (Smith and Blumstein 2008). Our results show that behavioural type (i.e. average behaviour) in risk-taking had a moderate influence on mortality risk, with contrasting effects depending on the mortality cause. Indeed, bolder individuals were (i) slightly more likely to be hunted, but were (ii) not more likely to be predated by dogs, or (iii) not less likely to die from natural causes (Table 1). On the other hand, (iv) shy individuals that got closer to roads during nighttime were more likely to die in a traffic accident. Individual predictability in risk-taking also had a substantial influence on certain cause-specific mortality risk. In particular, predictable individuals were (iii) more likely to be preyed upon by both human hunters and dogs, although the effect was relatively weak for dog predation (Table 1), but (vi) were not more likely to die from natural causes or road collisions. Our findings highlight the importance of considering among-individual differences in both average and intra-individual variance in behavioural traits and suggest that selection on behavioural traits may be underestimated when only average behavioural expression is considered, with human-induced selection also potentially acting on individual predictability.

**Table 1.**
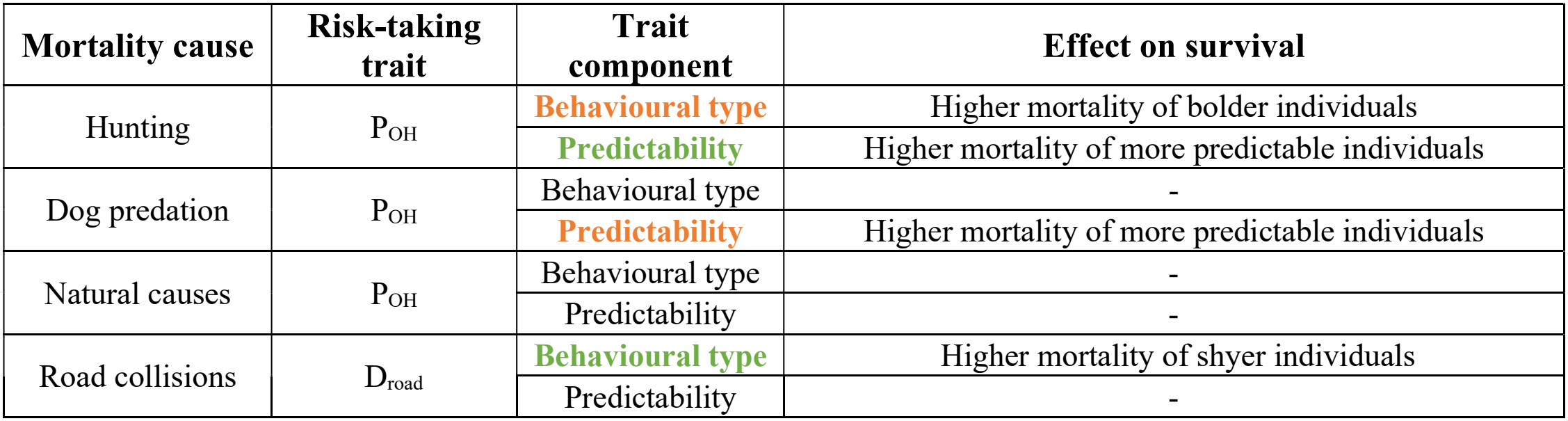
Summary of the results on the influence of individuals’ behavioural type and predictability in risk-taking on roe deer mortality risk. The trait components highlighted in bold green correspond to significant and non-negligible effects, with a practical significance value above 0.75. Observed trends are highlighted in bold orange and correspond to a practical significance value between 0.7 and 0.75.

| **Mortality cause** | **Risk-taking trait** | **Trait component** | **Effect on survival** |
|---|---|---|---|
| Hunting | P<sub>OH</sub> | **Behavioural type** | Higher mortality of bolder individuals |
|  |  | **Predictability** | Higher mortality of more predictable individuals |
| Dog predation | P<sub>OH</sub> | Behavioural type | - |
|  |  | **Predictability** | Higher mortality of more predictable individuals |
| Natural causes | P<sub>OH</sub> | Behavioural type | - |
|  |  | Predictability | - |
| Road collisions | D<sub>road</sub> | **Behavioural type** | Higher mortality of shyer individuals |
|  |  | Predictability | - |

### Influence of behavioural type in risk-taking on roe deer survival

Roe deer behavioural type seemed to little influence their mortality risk, except when considering among-individual differences in the diurnality of the distance to roads. Indeed, as predicted, shyer individuals that got further away from roads during the day compared to nighttime or closer to roads during the night compared to daytime, were more likely to die in a road collision. Other studies have shown that ungulate vehicle collisions were more frequent during the night and at dusk (Hothorn et al. 2015) and their occurrence was not influenced by traffic volume (Bíl et al. 2020). Indeed, roe deer tend to be more active during the night and at dusk, moving more (Bonnot et al. 2020), and visibility at night is reduced for drivers which may result in more car accidents. This result may seem counterintuitive with regards to our definition of boldness, because the latter relies on the assumption that individuals venturing closer to roads during the day, when traffic volume is more important, expose themselves to more risks (e.g. Bíl et al. 2020). However, boldness reflects an individual’s response to perceived risk, with traffic-induced disturbance (e.g. light or sound pollution, Iglesias-Merchan et al. 2018) representing a danger cue for roe deer. Shy roe deer might get further from roads during daytime because heavier traffic makes this time of the day perceived as the riskiest. However, since collision risk is actually higher during nighttime and twilights, such behaviour could be maladaptive (Sih et al. 2011, Hale and Swearer 2016) resulting either from a wrongful evaluation of risk or from unreliable environmental cues. One possible explanation is that shy individuals use open habitats at night but shift to safer closed habitats during daytime, requiring them to potentially cross roads at the riskiest time, with overall road-crossing activity in roe deer peaking around dawn and dusk (Kämmerle et al. 2017). If so, their behavioural response to perceived human disturbance might paradoxically increase their exposure to road mortality. On the other hand, we did not find any significant relationship between behavioural types, as measured by daytime use of open habitats, and mortality due to dog predation and natural causes, mainly starvation and diseases. Nonetheless, we found a slight trend suggesting that bolder individuals were 26% more likely to die from hunting. Despite increased vigilance and flight initiation distance when using open habitats during daytime (Bonnot et al. 2015), these antipredator strategies might not be efficient enough for bold roe deer to mitigate the risks due to hunting.

### Influence of predictability in risk-taking on roe deer survival

Unpredictable individuals were 31% more likely to survive than more predictable individuals to hunting pressure, the principal cause of death in our population (*Supplementary Material*). To a lesser extent, they were also more likely to survive from dog predation risk (Table 1). In contrast, predictability in risk-taking had no substantial influence on mortality from natural causes or road collisions. These results are coherent with the hypothesis that unpredictability may function as a strategy to avoid or limit predation risk (Briffa 2013). Indeed, prey that exhibit more unpredictable movements and escape trajectories should more successfully escape predators (Jones et al. 2011, Richardson et al. 2018). For example, a study on small rodents showed that species with more unpredictable movement patterns had a higher predator evasion ability (Moore et al. 2017). Additionally, prey unpredictability in usual movement and space use may also reduce the likelihood of being detected by predators, especially in risky habitats (Hertel et al. 2021), making more predictable and routine-forming individuals more vulnerable to stalking predators like hunters. Therefore, if predictability in risk-taking is a heritable trait (Prentice et al. 2020), human selection on this trait could lead to changes in the structure of the population in terms of intra-individual variability (Mysterud 2011). In this study, we defined predictability as intra-individual variability in risk-taking behaviour, which, as it is measured in the wild, also encompasses behavioural plasticity. Hence, we cannot exclude the possibility that our results partly reflect a survival advantage of more plastic individuals in risk-taking (Ciuti et al. 2012). Although it is not possible to completely disentangle plasticity and predictability in the wild, our results show that a greater behavioural variability offers a survival advantage in roe deer towards certain mortality threats.

### Conclusion and perspectives

Both behavioural type and predictability in risk-taking had a substantial influence on survival. However, the relationship between survival and behaviour was also dependent on the cause of mortality, highlighting the importance to consider cause-specific mortality when assessing the fitness consequences of among-individual differences in behaviour (e.g. Dingemanse et al. 2004). In addition to different mortality causes, habitat differences could further mediate the effects of personality on survival. Habitat-specific differences in survival have been identified in this roe deer population (Brunot 2025) and the influence of personality and predictability on survival might depend on habitat quality (resource abundance, risk, conspecific density, e.g. Brehm and Mortelliti 2024). Furthermore, survival is only one component of individual performance and personality is also likely to influence reproductive success. For example, in the same roe deer population, Monestier et al. (2015) showed that fawns born from proactive mothers had a higher survival than fawns from reactive mothers in open habitats, while fawns born from reactive mothers had a better survival in closed forested habitats than fawns from proactive mothers. To better understand the link between movement-based personality traits and individual performance, studies should integrate various components of fitness and behaviour, while considering the different contexts encountered by wild animals.

## Acknowledgements

We thank the local hunting associations, the Fédération Départementale des Chasseurs de la Haute Garonne, and numerous co-workers and volunteers for their assistance.

## Ethics statement

All capture and tagging procedures were carried out by experienced and trained handlers. These protocols were approved by the French Ministry for Research and Higher Education and the ethics committee n°115 (project numbers Apafis#39320 and Apafis#7880).

## Supplementary material; Mortality threats across the year

**Figure A1.1.**
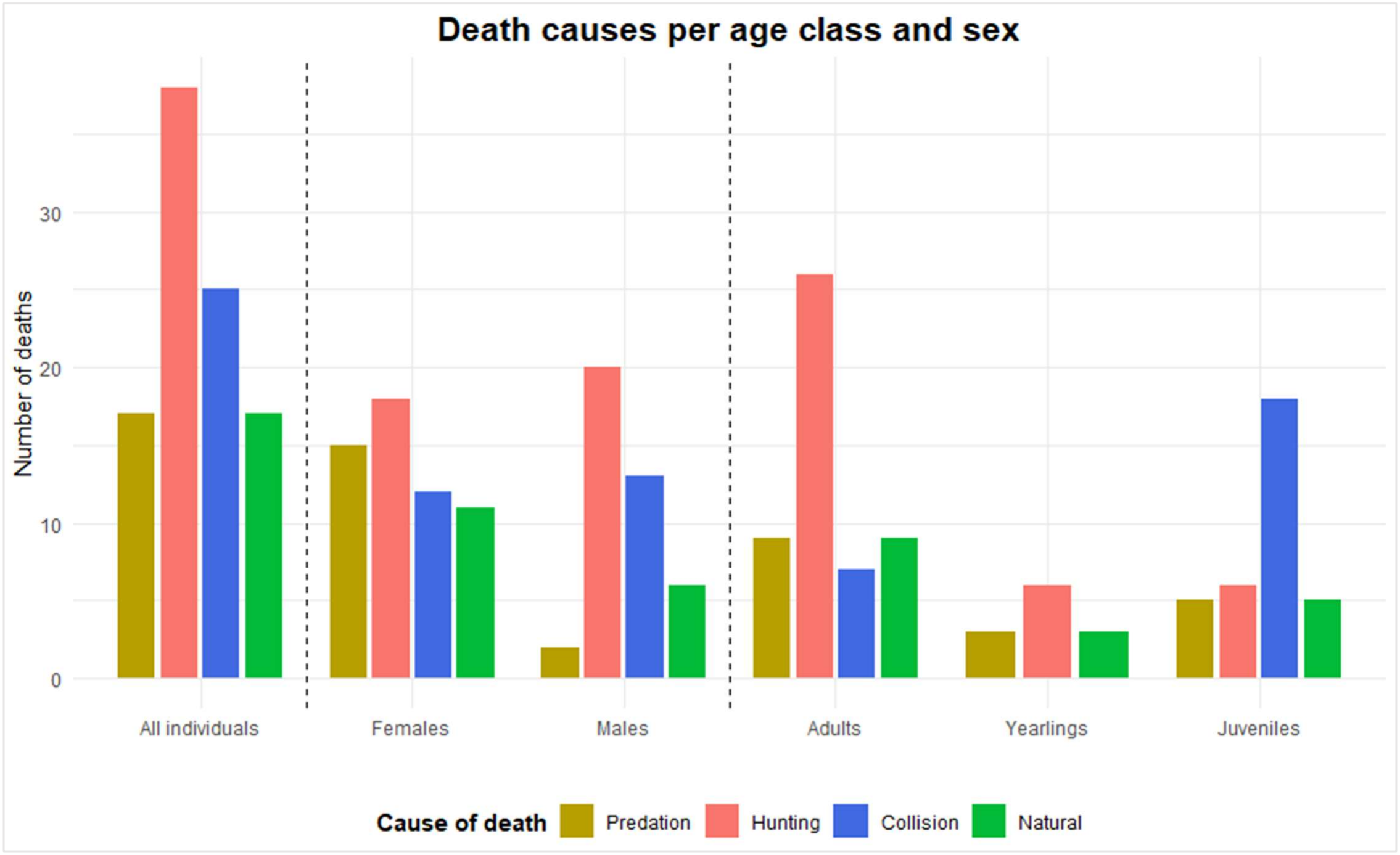
Summary of the number of death events of roe deer recorded for each cause of death. Predation corresponds to individuals killed by dogs, while hunting represents hunted and poached animals. Collision corresponds to death following a collision on a road with a vehicle. Natural causes of death are starvation or diseases.

**Figure A1.2.**
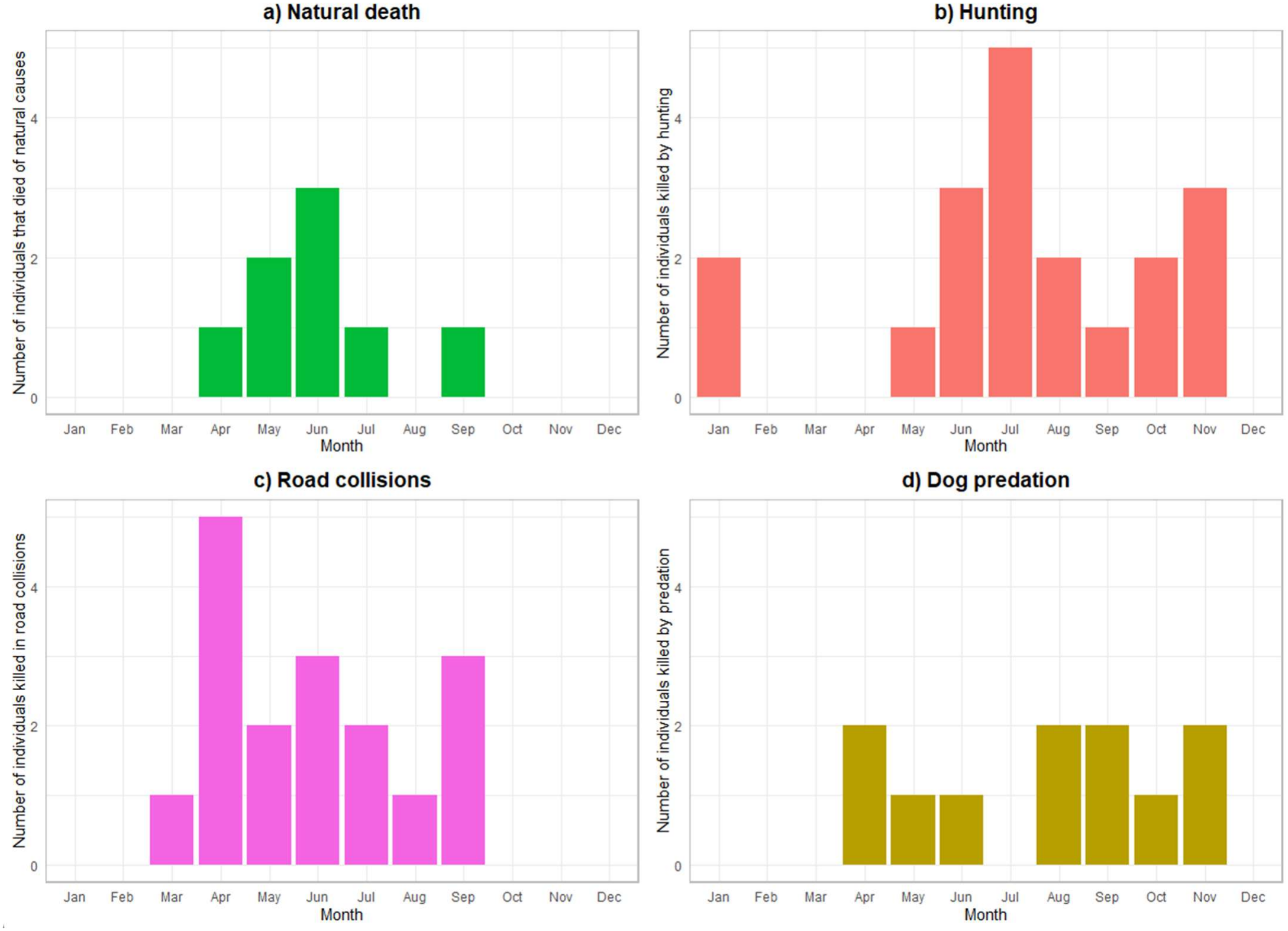
a-d). Monthly distribution of cause-specific mortality events, pooled across years (2004 – 2025). Natural causes of death (a) correspond to diseases or starvation. Panel (b) corresponds to hunting, panel (c) to road collisions and panel (d) to dog predation. Very few individuals were monitored until December due to collar drop-off, so no death events were recorded that month.

